# Nuclear progesterone receptors regulate pain through delta opioid receptors

**DOI:** 10.64898/2026.12.29.777383

**Authors:** Daniel Etcheberrigaray, Huayu Sun, Fayaz Naqshbandi, Phoebe van den Oord, John Williamson, Jaideep Kapur, Suchitra Joshi

## Abstract

Nuclear progesterone receptors (PRs) regulate pain responses; brain-wide PR absence protects female mice from pain while PR activation increases pain susceptibility. The molecular mechanisms underlying these effects remain unclear. We assessed whether PR’s pain-modulating actions occur via opioid receptors, which form the endogenous analgesic system.

We used adult female mice expressing PRs or lacking them in the central and peripheral nervous system (PRKO). We also used PR agonist segesterone or PR antagonist RU-486 as well as ovariectomy to alter PR signaling. Opioid receptor expression was assessed using qRT-PCR, western blotting, and immunohistochemistry. AMPA receptor-mediated synaptic currents of somatosensory cortical layer 2/3 neurons were measured using slice electrophysiology. Delta opioid receptors (DORs) were activated using the specific agonist SNC80 and blocked using the non-peptide antagonist naltrindole. Cephalic pain was evoked using systemic nitroglycerin administration, and extracephalic pain was evoked by formalin injection in the hind paw. Mechanical periorbital and paw withdrawal thresholds were evaluated using von Frey monofilaments. AAV-mediated gene delivery was used to delete PR expression from principal neurons of the somatosensory cortex of PR^fl/fl^ mice.

PRKO mice were resistant to cephalic and extracephalic pain. PRKO mice had higher cortical DOR mRNA and protein expression, whereas mice treated with PR agonist segesterone had lower cortical DOR expression. The cortex of PRKO mice also had stronger expression of mRNA encoding encephalin and dynorphin. Pharmacological PR blockade also increased cortical DOR mRNA expression. PR-regulated changes in DOR immunoreactivity were particularly strong in layer 2/3 neurons of the somatosensory cortex. These neurons receive projections from PR-expressing layer 4 neurons, and DOR activation reduced the AMPA receptor-mediated current frequency of layer 2/3 neurons. DOR blockade abolished the differences in pain behavior between PRKO and WT mice. Finally, somatosensory cortex-specific PR deletion increased DOR mRNA expression and conferred protection from cephalic pain.

These studies have identified DOR as a molecule regulating pain-suppressing actions of PR signaling blockade and elucidated a functional link between PR signaling, DOR expression, and pain susceptibility.

**Highlights:**

- PR activation down-regulates somatosensory cortical DOR expression and PR blockade upregulates DOR expression.
- DOR function regulates AMPA receptor-mediated synaptic transmission of layer 2/3 somatosensory cortical neurons.
- A functional link exists between PR-regulated changes in DOR expression and pain susceptibility.

## Introduction

Women during their reproductive years are more susceptible to chronic pain, including migraines, neuropathic pain, and temporomandibular pain, [1]. Reproductive cycle-linked rise and fall of progesterone and estrogen regulate sensory sensitivity and pain responses in women and female animals [2-7]. For example, some women experience migraines only during menstruation, called menstrual migraines, while many others are more susceptible to experiencing intense headaches and sensory hypersensitivity during this period [8, 9]. Women suffering from temporomandibular disorder (TMD) also experience increased pain during menstruation [10]. Similarly, dysmenorrhea patients have lower pressure pain thresholds, larger areas of pain distribution, and lasting pain responses even after cessation of stimulation during the perimenstrual period [11]. Despite this clinical evidence linking female reproductive hormones and pain, molecular mechanisms underlying hormonal regulation of pain pathophysiology remain incompletely understood.

Progesterone exerts genomic actions by activating nuclear progesterone receptors (PRs). There is strong PR expression in the somatosensory cortex, which critically regulates pain perception and susceptibility [6, 12]. We found that PR agonist treatment lowers periorbital and hind-paw mechanical withdrawal thresholds in female mice [6]. These effects are abolished in mice lacking PR expression in the central and peripheral nervous system. Furthermore, PR knockout mice are also resistant to migraine-associated pain, while in animals treated with the selective PR agonist segesterone, even a subthreshold migraine stimulus evokes pain [6, 12]. These findings implicate PR signaling in regulating cephalic and somatic sensory processing and pain. However, the molecular mechanisms underlying these effects remain unclear.

The opioid system plays a major role in regulating pain transmission and analgesia. Three types of opioid receptors, mu (MOR), delta (DOR), and kappa (KOR), are widely expressed in the brain. Opioid receptors are localized in the neuronal soma and axon terminals; they are activated by endogenous ligands, β-endorphins, derived from proopiomelanocortin POMC (MOR), enkephalins (DOR and KOR), and dynorphins (KOR) [13, 14]. Opioid receptors exert analgesic actions by modulating neuronal activity and synaptic transmission [15]. These receptors are expressed throughout the cortex, including in the somatosensory cortex [16, 17], and may regulate cortical pain processing.

Female reproductive hormones progesterone and estrogen are known to regulate opioid receptor expression [18, 19]. However, whether progesterone-PR signaling regulates cortical opioid receptor expression remains unexplored. We evaluated if a functional link exists between PRs, OPRs, and pain.

## Materials and Methods

Segesterone, naltrindole hydrochloride, 17β-estradiol, and other common chemicals were obtained from Sigma-Aldrich. Nitroglycerin was obtained from American Regent (Shirley, NY). Delta opioid receptor agonist SNC80 was purchased from Tocris (Biotechne).

### Animals

Animals were handled according to a protocol approved by the University of Virginia Animal Care and Use Committee (ACUC), compliant with the ARRIVE guidelines. All the animals had ad libitum access to food and water and were maintained on a 12-hour light and 12-hour dark cycle (lights on at 6 AM, lights off at 6 PM). Adult C57BL6 female (50- to 70-day-old) mice were obtained from Charles River and housed 3 to 5 per cage. Additionally, we also used female PR^fl/fl^ mice, those lacking progesterone receptor expression in the brain (PRKO), and their littermate wild-type mice, and mice expressing a Cre recombinase under Pgr control [20, 21]. We have described these mice in our prior studies [6, 22, 23].

Mice with intact ovaries were used for all the studies except for the studies involving PR agonist segesterone treatment.

PRs were blocked with a dual PR/glucocorticoid receptor antagonist RU-486 (10 mg/kg, subcutaneous, administered daily for 4 days).

### Ovariectomy and hormone treatment

Bilateral ovaries were removed under isoflurane anesthesia ^27^. Experiments were performed after 10-12 days of recovery. The animals were primed with 17β-estradiol (10 μg/animal, subcutaneous), and 2 days later with segesterone (10 mg/kg, subcutaneous). Estrogen-primed mice treated with vehicle (20% β-hydroxycyclodextrin) served as controls.

#### Stereotaxic AAV injections

AAV9 expressing flex-tdTomato (Addgene #28306-AAV9) was stereotaxically injected in the somatosensory cortex of Pgr-Cre mice [24]. The mice were transcardially perfused two weeks later and 40 μm-thick brain sections were labeled with DAPI (0.1 μg/ml) to label nuclei.

AAV9 expressing CaMKII-Cre-GFP (pENN.AAV.Cam-KII.HI.GFP-Cre.WPRE.SV40, Addgene #105551) or CaMKII-GFP (pENN.AAV.CamKII0.4.eGFP.WPRE.rBG, Addgene # 105541) was stereotactically injected (five injection sites per hemisphere, 150 nl/site) in the bilateral somatosensory cortices of PR^fl/fl^ mice [12, 24]. Two weeks later, migraine pain susceptibility was measured. After recording the basal periorbital pain threshold, NTG (3 mg/kg) was injected, and the pain threshold was re-assessed 2 hr later. At the end of the experiment, the animals were transcardially perfused and 40 μm-thick sections were collected in six groups. One group of sections was immunostained with NeuN (details below). GFP expression spread was used to assess the degree of transduction.

Another cohort of PR^fl/fl^ mice with unilateral injections of AAV9 expressing CaMKII-Cre-GFP was used to assess the reduction in PR expression using immunohistochemistry or qRT-PCR. The uninjected hemisphere served as control for these mice.

AAV9 expressing flexed tdTomato (CAG-driven flex-tdTomato, Addgene #28306) was also stereotaxically injected into the somatosensory cortex of Pgr-Cre mice. The animals were transcardially perfused 2 weeks later, and the tdTomato-labeled PR-expressing somatosensory cortical neurons and their projections were imaged using confocal imaging.

### Real-time PCR

We evaluated opioid receptor and endogenous ligand peptide expression in the combined somatosensory, anterior cingulate, insular, and motor cortices using qRT-PCR. Total RNA was isolated using TRIzol reagent and converted to cDNA using the iScript cDNA synthesis kit (Bio-Rad) as described before [6]. The qPCR was carried out using the ΔΔCt method and SYBR Green reagent. The primers are listed in Table 1 and have been used in a prior study [25]. Ovariectomized estrogen-primed animals were treated with segesterone or vehicle, and the tissue was harvested two days later. Additionally, we also used gonadally intact PRKO and WT females to evaluate OPR and ligand peptide mRNA expression.

**Table 1:**
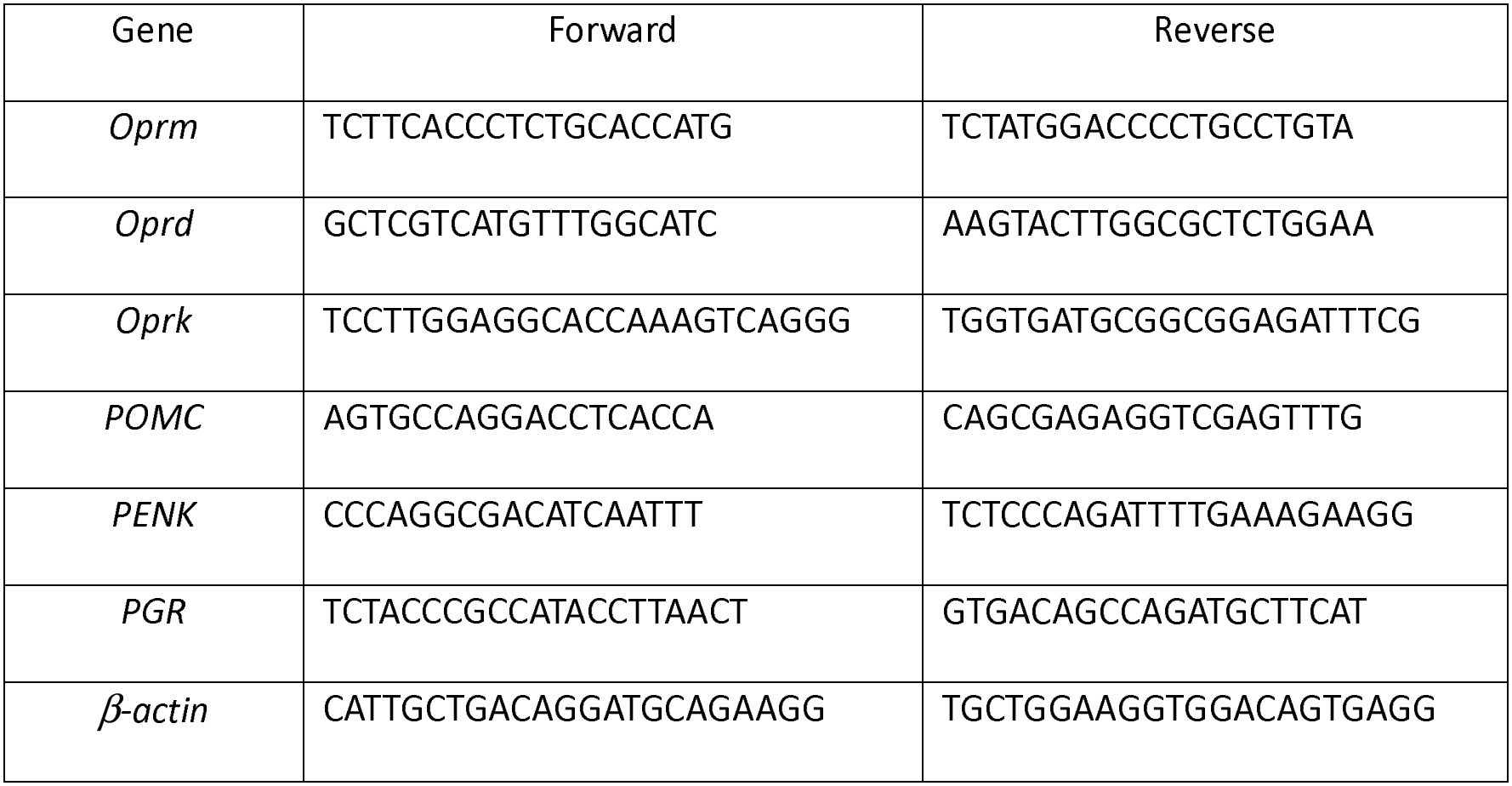
Primers used in the qPCR assay.

The qRT-PCR assay was also performed using tissue isolated from PR^fl/fl^ mice expressing Cre-GFP to confirm deletion of PRs from the somatosensory cortex of injected hemisphere and changes in the DOR induced by PR deletion. We used mRNA isolated from the uninjected hemisphere as a control.

#### Antibodies

Primary antibodies used in these studies include anti-DOR (1:500, ab283692, Abcam), neuronal marker protein anti-NeuN (1:1000, MAB377, Millipore), cortical layer 4 protein anti-NECAB1 (1:1000, OTI2H5, Origene), and anti-PR (1:200, ab101688, Abcam). Alexa Fluor 594- and 488-labeled secondary antibodies (1:500, Invitrogen) were used to detect primary antibody binding.

#### Immunohistochemistry

Animals were transcardially perfused with 4 % PFA and processed as described previously [24]. For all immunohistochemistry, we serially collected 40 μm-thick sections spanning +1.34 mm to –2.16 mm from Bregma in six groups. We performed DOR immunostaining on every 6^th^ section. The images were obtained using a Nikon Eclipse confocal microscope (10 × 0.75 NA objective) with 10 μm-thick optical section thickness and 1024 X 1024-pixel resolution.

### Image analysis

DOR expression in the somatosensory cortex was quantified with FIJI using the following method [26]. After assembling maximum intensity projections of confocal microscopy images, ROIs were drawn around the somatosensory cortex and striatum of both hemispheres using the Paxinos and Franklin mouse brain atlas [27]. An additional ROI was drawn around a section of the corpus callosum to measure background fluorescence. The mean fluorescence intensity of all ROIs was measured, and then the intensity of the corpus callosum was subtracted from that of the somatosensory cortex and striatum ROIs. The fluorescence intensity of the somatosensory cortex was normalized to that of the striatum, and this normalized value was averaged across hemispheres.

To quantify layer-specific changes in DOR expression, we followed a similar procedure in FIJI. Using confocal microscopy images stained for DORs, NECAB1, and DAPI, we assembled maximum intensity projections and drew ROIs around the somatosensory cortex and striatum in both hemispheres. Using NECAB1 staining in the somatosensory cortex, additional ROIs were drawn to capture the somatosensory cortex above and below the NECAB1-labeled layer 4. An ROI to capture the NECAB1 layer of the somatosensory cortex was drawn by applying the ROI manager’s XOR function to the ROIs for the entire, upper, and lower somatosensory cortex. As before, background fluorescence was measured from the corpus callosum and subtracted.

### Periorbital pain assessment

Periorbital pain was assessed in WT and PRKO mice treated with or without a DOR antagonist, naltrindole (3 mg/kg, ip) administered 30 min after NTG (3 mg/kg, ip) as described in our prior studies [6, 12].

### Formalin test

The animals were acclimatized to chambers with a wire grid for 1 hr each on two days before testing. On the day of the experiment, animals were acclimatized for 1 hr and then von Frey filaments were presented to the right hind paw; the starting filament was 0.6 g. The withdrawal threshold was calculated using Chaplan’s up-down method. Formalin (2.5%, 5 μl) was injected mid-plantar in the right hind paw with a 30G needle. An hour after formalin injection, the paw withdrawal thresholds were again measured.

In a separate cohort of animals, DOR antagonist naltrindole (3 mg/kg) was administered 7 min after formalin injection, and the pain was assessed as above.

### Western blotting

Total protein was isolated from cortical tissue of WT and PRKO mice and from those treated with vehicle or segesterone using RIPA lysis buffer as described previously [28]. 50 μg proteins were resolved on 10% SDS-PAGE and transferred to PVDF membranes. Standard Western blotting procedures were used to detect DOR expression using anti-DOR (1:1000, ab176324, Abcam) antibody. The expression of β-actin (1:1000, clone AC74, Sigma-Aldrich A2228) was used for loading normalization.

HRP-tagged anti-rabbit or anti-mouse antibodies (Bio-Rad) were used, and the signal was detected using Western Lightning Chemiluminescence Reagent Kit (Perkin Elmer) on a Bio-Rad ChemiDoc imaging system. The signal intensity was quantified using the Image Lab program (Bio-Rad).

### Electrophysiology

Standard voltage-clamp recordings were performed to assess the impact of DOR activation on AMAP receptor-mediated action potential-dependent excitatory post-synaptic currents (sEPSCs) of somatosensory cortical layer 2/3 neurons as described in our prior studies [22, 29]. Briefly, coronal brain slices (300 μm thick) containing the somatosensory cortex were prepared from female 40–60 day-old C57BL/6 mice using an oscillating tissue slicer (Leica VT 1200, Leica Biosystems Nussloch GmbH, Nussloch, Germany). Oxygenated slicing buffer and artificial cerebrospinal fluid (aCSF) were used for preparation and maintenance of the slices. The slices were perfused with oxygenated aCSF containing NMDA receptor blocker (APV 50 μM) and GABA-A receptor blocker (picrotoxin 100 μM) during recording. Patch pipets of 5-6 mΩ resistance were filled with a cesium methane sulfonate-containing internal solution [30]. The neurons were held at -65 mV. All the recordings were performed at room temperature. After obtaining a stable recording for 5 min, the slices were perfused with external solution containing DOR non-peptide agonist SNC80 (1 μM). The currents were analyzed using MiniAnalysis software.

Standard current clamp recordings were performed to measure passive membrane properties: resting membrane potential, cell input resistance, and the membrane time constant, and active membrane properties: action potential (AP) threshold, AP amplitude, half-width, and conductance velocity as described in our prior studies [30, 31].

### Data analysis

We used GraphPad Prism 10 to analyze the data. For normally distributed data, the mean and SEM were plotted and compared using Student’s t-test and two-way ANOVA followed by post-hoc pair-wise comparisons. For non-normal data were compared the Mann-Whitney test. The data were considered significant at p<0.05.

## Results

### Mice lacking PR expression in the brain and peripheral nervous system (PRKO) are resistant to cephalic and extracephalic pain

We assessed cephalic and extracephalic somatic pain susceptibility in female PRKO and wild-type mice. We measured mechanical pain thresholds using von Frey monofilaments presented to the periorbital region or hind paw, before and after pain induction. We used systemic NTG (3 mg/kg) to evoke cephalic pain and formalin (2.5%, 5 μl) injection to the hind paw (Fig. 1A, 1C) to evoke extracephalic pain. The periorbital basal mechanical thresholds were similar in WT and PRKO mice (Fig. 1B). NTG caused a substantial lowering of the periorbital pain threshold in WT mice (Fig. 1B, n=6, p<0.0001, Two-way ANOVA, uncorrected Fisher’s LSD, Supplementary Table 1) but not in PRKO mice (Fig. 1B, n=5, p=0.13). Similarly, formalin lowered the paw withdrawal threshold in WT mice (n=11, p=0.019, Two-way ANOVA, uncorrected Fisher’s LSD, Supplementary Table 2), but the withdrawal threshold remained unchanged in PRKO mice (n=9, Fig. 1D, p=0.61). Together, these results indicated that PR deletion protected animals from cephalic and extracephalic somatic pain.

**Figure 1:**
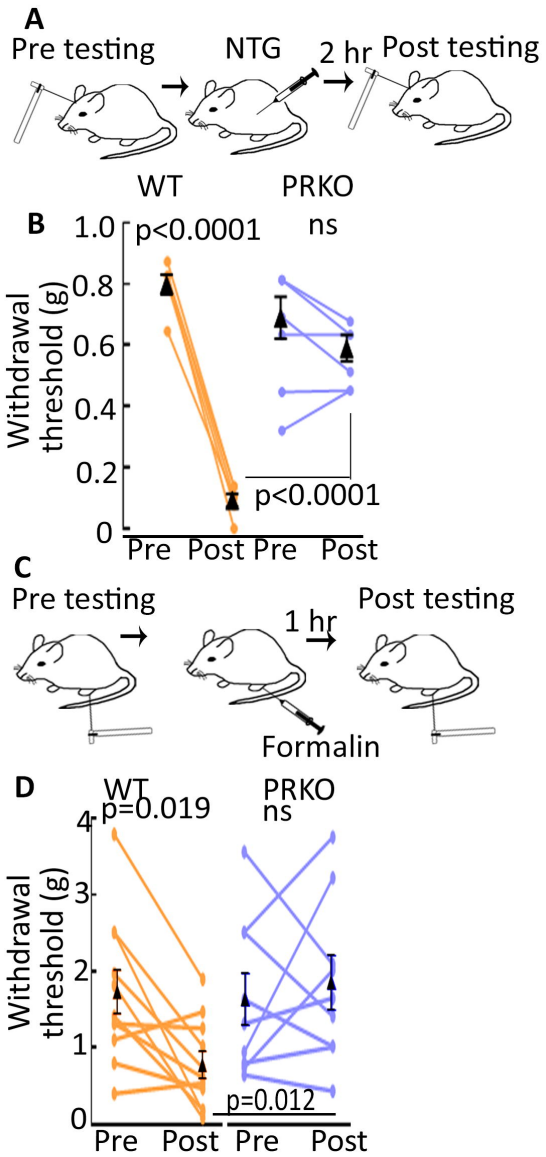
PRs regulate cephalic and somatic pain susceptibility. **(A)** Schematic of the experiment. Periorbital mechanical pain was assessed in the WT and PRKO mice before and after NTG (3 mg/kg) administration. **(B)** The pain threshold in individual WT and PRKO mice, n=6 each. The group averages (black triangles) along with SEM are also plotted. Two-way ANOVA: interaction p<0.001, F (1, 1) = 51.15, the row factor p<0.0001, F (1, 18) = 89.99, and the column factor P=0.0002, F (1, 18) = 21.13. The p-values of post-hoc pairwise comparisons are marked on the graph. Please refer to Supplementary Table 1 for details of the statistical comparisons. **(C)** Schematic of the evaluation of hind paw mechanical pain threshold using a formalin assay. 5 μl of 2.5% formalin was injected into the hind paw. **(D)** The paw withdrawal threshold in individual WT and PRKO mice before and 1 hr after formalin injection, n=11 WT and 9 PRKO mice. The same paw was tested before and after. The group averages (black triangles) and SEM are also plotted. Two-way ANOVA revealed a significant interaction between rows and columns (F (1, 36) = 4.103, p=0.05). The p-values of post-hoc pairwise comparisons are noted on the graph. Please refer to Supplementary Table 2 for details of the statistical comparisons.

### Blocking PR signaling increased cortical DOR mRNA expression

Opioid receptors and their ligand peptides are expressed in the brain and constitute the endogenous pain-regulating system. To understand the molecular mechanisms underlying the pain-suppressing effects of PR deletion, we focused on opioid receptors. Using a qRT-PCR assay, we compared mRNA expression of three opioid receptors, delta, kappa, and mu, in combined somatosensory, insular, anterior cingulate, and motor cortical tissue from female PRKO (n=7) and WT (n=8) mice. DOR mRNA expression was higher in PRKO than in WT mice (Fig. 2A; p=0.028, Student’s t-test, t=2.477, df=13). Kappa and Mu opioid receptor expression was similar between PRKO and WT females (Fig. 2A).

**Figure 2:**
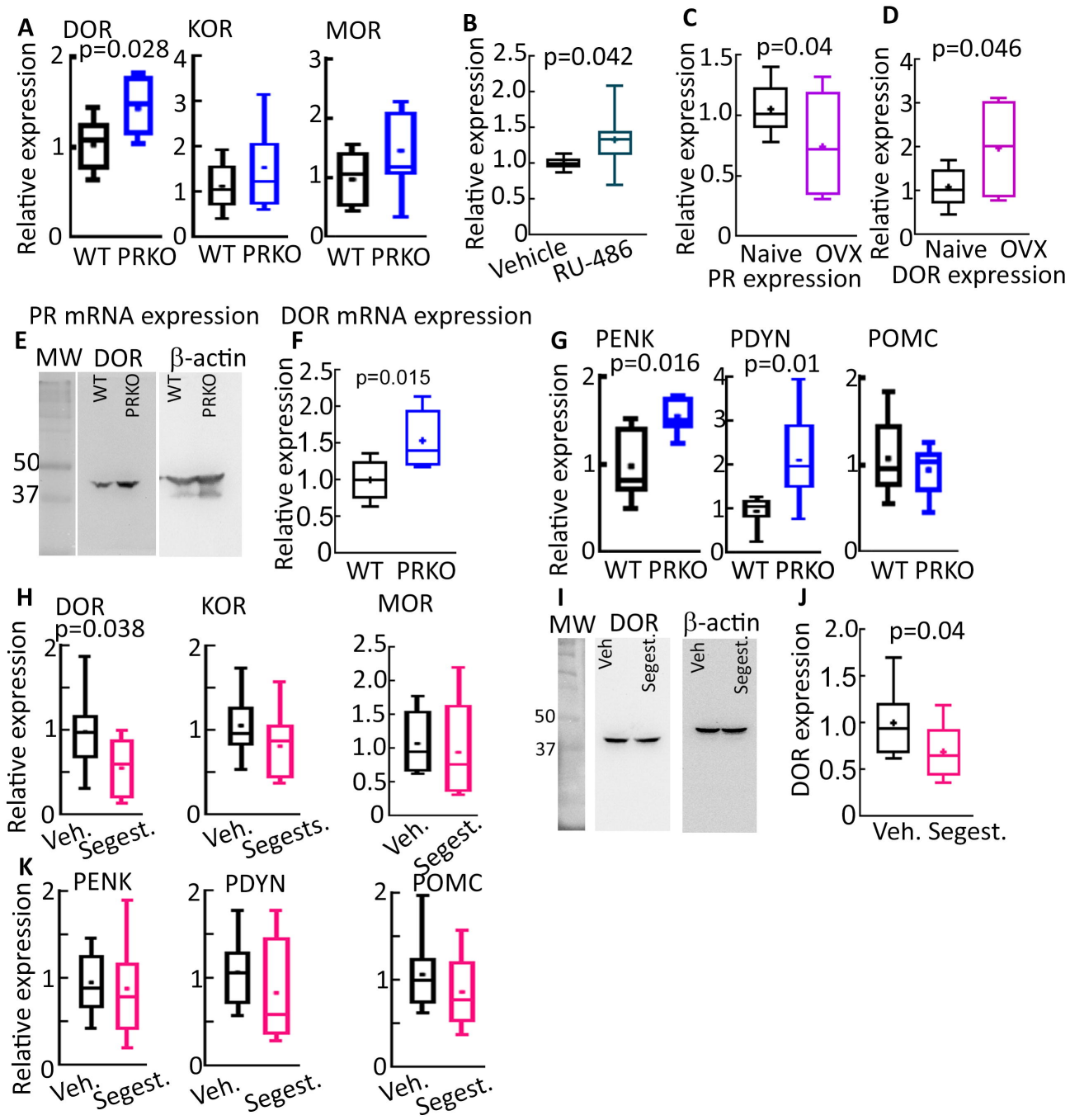
PRs regulate cortical opioid receptor expression. **(A)** DOR, KOR, and MOR mRNA expression, n=7 PRKO, n=8 WT mice. The Student’s t-test (t=2.477, df=13) p-value is marked. The “+” sign marks the mean in this and subsequent panels. **(B)** DOR mRNA expression in the vehicle (n=6) and RU-486 (n=7)-treated mice. The p-value of a one-tailed t-test with Welch’s correction is noted on the graph, t=2.030, df=6.575. **(C)** PR mRNA expression in the naïve (n=9) and ovariectomized females (n=8). The p-value of a one-sided t-test with Welch’s correction is noted on the graph. **(D)** DOR mRNA expression in the naïve (n=5) and ovariectomized (n=6) female mice. The p-value of a one-tailed t-test with Welch’s correction is noted on the graph**. (E)** A Western blot showing DOR and housekeeping β-actin protein expression in the WT and PRKO mice. The molecular marker (MW) bands at 50 and 37 kDa are noted. **(F)** DOR protein expression in the PRKO and WT mice, n= 5 each; the p-value of Student’s one-sided t-test (t=2.569, df=9) is marked. **(G)** The expression of endogenous opioid receptor ligands, pre-enkephalin (PENK), predynorphin (PDYN), and Proopiomelanocortin (POMC), n=7 PKRO and 8 WT. The p-values of the Student’s t-test (t=3.117, df=11 for pENK and t=2.812, df=12 for pDYN) are marked. **(H)** DOR, KOR, and MOR mRNA expression in the vehicle- (n=10) and segesterone-treated mice (n=9). The p-value of the Student’s t-test (t=2.266, df=16) is noted. **(I)** A Western blot showing DOR and β-actin protein expression in the vehicle- and segesterone-treated mice. MW marks molecular weight bands of 50 and 37 kD. **(J)** The DOR protein expression in the vehicle- and segesterone-treated mice, n=8 each, unpaired t-test with Welch’s correction, p=0.04, t=1.886, df=13.35. **(K)** The expression PENK, PDYN, and POMC mRNA in the vehicle- (n=10) and segesterone-treated (n=9) mice.

Because PRKO mice lacked PRs throughout development, we assessed whether blocking PR signaling in adult mice also increased cortical DOR expression. RU-486 is a dual PR/glucocorticoid receptor antagonist clinically used for its anti-PR properties [22, 24, 32]. Animals received daily injections of RU-486 (10 mg/kg), a dose and treatment duration selected from our prior study [24] for four days, and the tissue was isolated 24 hr after the last injection for the DOR mRNA measurements. RU-486-treated animals had higher DOR expression (n=7) compared to vehicle-treated animals (n=6; p=0.042; unpaired t-test with Welch’s correction; Fig. 2B). Thus, pharmacological blockade of PRs also increased cortical DOR expression.

Besides pharmacological blockade of PRs, we also evaluated the effect of removing ovaries from the adult females, which lowers circulating progesterone (3.7 ± 0.5 ng/mL, n=4) and estrogen (0.46 ± 0.3 pg/mL, n=4) levels. Because estrogens stimulate PR expression, we first compared PR mRNA expression between ovariectomized and intact females. PR mRNA expression in the ovariectomized mice was lower than in mice with intact ovaries (Figure 2C; n=9 naïve and 8 ovariectomized females, t=1.941, df=9.979, p=0.04, one-sided Student’s t-test with Welch’s correction). Then, we evaluated DOR expression and found it to be higher in the ovariectomized mice compared to females with ovaries (Fig. 2D; n=5 naïve and 6 OVX; t=1.940, df=7.181, p=0.046, one-sided Student’s t-test with Welch’s correction). The DOR expression in ovariectomized mice was 197 ± 41% of that in the naïve females.

We confirmed that the upregulated DOR mRNA expression in the PRKO mice translated to higher protein expression using western blotting. Consistent with the qRT-PCR assay, the DOR protein was also higher in the PRKO mice than in the WT mice (Fig. 2E and 2F, n=5 each; p=0.01, Student’s t-test, t=2.569, df=9).

Enkephalin, dynorphins, and endorphins are endogenous OPR ligands, and stronger expression of the receptors and ligands would lead to robust endogenous opioidergic signaling in the PRKO mice. Therefore, we also assessed the ligand expression in the PRKO mice. The expression of proenkephalin mRNA encoding the DOR ligand enkephalin was higher in the PRKO mice than the WT mice (Fig. 2G, p=0.01, Student’s t-test t=3.117, df=11). Furthermore, the mRNA expression of prodynorphin encoding the kappa opioid receptor ligand dynorphin was also higher in the PRKO mice (Fig. 2G, p=0.016, Student’s t-test t=2.812, df=12), while that of the pro-opiomelanocortin (POMC) was similar between the PRKO and WT mice. Together, these studies suggest that PR blockade strengthens opioidergic signaling.

### PR activation reduced cortical DOR expression

In contrast to the pain-suppressing effects of PRKO, we have found that PR activation increases pain susceptibility [6, 12]. The observed upregulation of DORs in PRKO mice raised the possibility that PR activation down-regulated DOR expression. To assess this, we used ovariectomized mice treated with PR agonist segesterone or vehicle. The animals were ovariectomized to eliminate endogenous hormonal fluctuations and their influence on PR expression and activation. Ten to twelve days later, the animals received estrogen priming to restore PR expression, followed two days later by a single dose of the PR agonist segesterone (n = 9) or vehicle (n = 10); the tissue was harvested two days later.

The DOR mRNA expression was lower in the segesterone-treated females than in the vehicle-treated controls (n=10 each, Fig. 2H; p=0.037, Student’s t-test t=2.266, df=16). However, kappa, and mu opioid receptor mRNA expression was similar between vehicle- and segesterone-treated mice (Fig. 2H). Western blotting also confirmed reduced DOR protein expression in the cortical tissue of segesterone-treated mice (Fig. 2I and 2J, p=0.04, one-sided Student’s t-test t=1.886, df=13.35).

Although DOR expression was lower in the segesterone-treated mice, the expression of OPR ligands proenkephalin, prodynorphin, and POMC was similar between the vehicle- and segesterone-treated mice (Fig. 2K).

Together, these studies revealed that PR signaling negatively regulates cortical DOR expression.

### Stronger DOR expression in the somatosensory cortex of PRKO mice and weaker expression in the segesterone-treated mice

The somatosensory cortex has strong PR expression, and suppressing somatosensory cortical neuronal activity alters migraine pain [12, 24]. Our preliminary studies have also found somatosensory cortical activation in chronic neuropathic pain [33]. Therefore, we focused on this cortical region to characterize DOR expression in depth. The DOR immunoreactivity was diffuse and perisomatic (Fig. 3A-3F). Staining was stronger in PRKO mice (Fig. 3D-3F) than in WT mice (Fig. 3A-3C). Most of the DOR immunoreactivity was concentrated in the barrel cortex of WT mice. In the PRKO mice, the DOR immunoreactivity was not only stronger in the barrel cortex but also in the non-barrel areas of the somatosensory cortex (Supplementary Figure 1). We quantified the DOR staining intensity as described in the methods. The staining intensity in the somatosensory cortex, normalized to that in the striatum, was higher in the PRKO mice than in the WT mice (Fig. 3G, n=5 each, p=0.03, one-tailed Mann-Whitney test), and the difference between WT and PRKO mice was particularly strong in the caudal somatosensory cortical slices (Fig. 3H).

**Figure 3:**
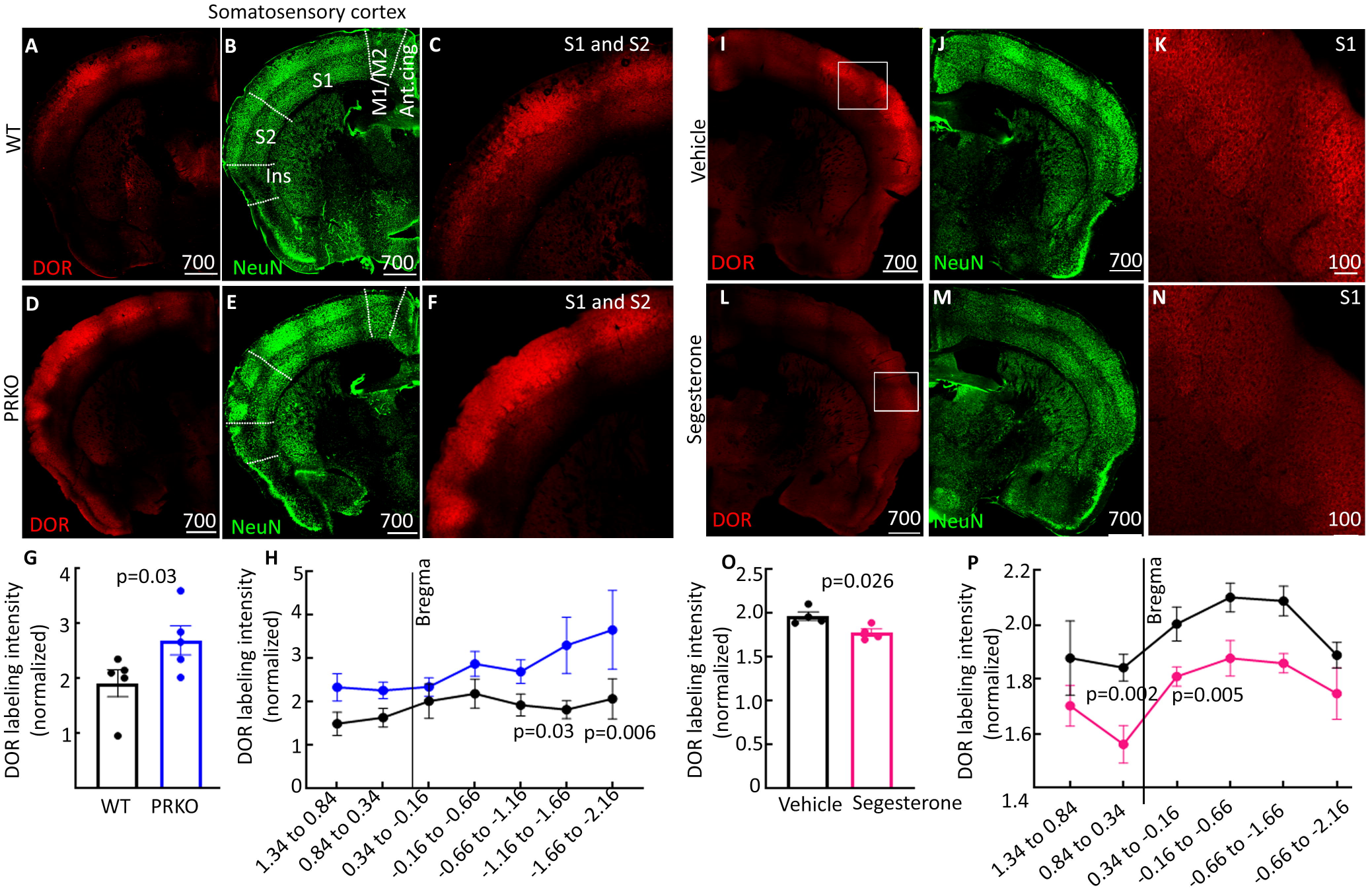
PRs regulate DOR immunoreactivity in the somatosensory cortex. **(A, D)** DOR immunoreactivity in the somatosensory cortex of wild-type and PRKO mice, respectively. All the scale bars in this and other panels in this figure are in μm. **(B, E)** NeuN immunoreactivity in the same sections marking neurons. The anterior cingulate, primary and secondary somatosensory, motor, and insular cortices are marked**. (C, F)** A magnified portion of the somatosensory cortex from the images in A and D. (G) DOR immunolabeling intensity in the WT and PRKO mice, n=5 each. The p-value of the unpaired one-sided t-test with Welch’s correction (t=2.157, df=7.955) is marked. **(H)** The DOR labeling intensity across the rostro-caudal spread of the somatosensory cortex. n= same as in G. The line marks the position of Bregma. Repeated-measures ANOVA showed significant group differences (F (1, 49) = 18.30, P<0.0001). The p values of post-hoc comparisons at a given slice position are noted. (I, L) DOR immunoreactivity in the representative slices of the vehicle- and segesterone-treated animals, respectively. (J, M) NeuN immunoreactivity in the same sections marking neurons. **(K, N)** A magnified portion of the somatosensory cortex from the images shown in E and H. **(O)** DOR immunoreactivity in vehicle- and segesterone-treated mice, n=4. The p-value of the unpaired one-sided t-test with Welch’s correction (t=2.955, df=5.868) is marked. **(P)** The DOR immunolabeling intensity across the rostro-caudal spread of the somatosensory cortex. n= same as in O. The line marks the position of Bregma. Repeated-measures ANOVA showed significant group differences (F (5, 34) = 5.321, P=0.0010) and row differences (F (1, 34) = 25.95, P<0.0001).

PRs are also expressed in the anterior cingulate and insular cortices [6]. Therefore, we also evaluated if PR deletion increased DOR immunoreactivity in these cortical regions. The DOR immunoreactivity in the anterior cingulate cortex was comparable between the PRKO and WT mice (Supplementary Fig. 2A-2D), and the quantification confirmed comparable expression in the PRKO and WT mice (Supplementary Fig. 2Q, p=0.3, t=0.5191, df=4.449, unpaired one-sided t-test with Welch’s correction).

As in the somatosensory cortex, DOR expression in the insular cortex of PRKO mice also appeared to be stronger than that in the WT mice (Supplementary Fig. 2E-2H). The quantitative comparison of the labeling intensity also revealed stronger DOR expression in the insular cortex of PRKO mice than in the WT mice (Supplementary Fig. 3R; p=0.03, t=2.285, df=6.498, unpaired one-tailed t-test with Welch’s correction).

The sensory thalamic nuclei (ventroposterolateral, VPL, ventroposteromedial, VPM, and posterior, PO) are also a part of the ascending pain network and project to the somatosensory cortex [34, 35]. Therefore, we also assessed DOR expression in this subcortical region. Compared to the cortical DOR labeling, that in the sensory thalamus was weaker. Diffuse DOR immunolabeling was evident in the PO; however, not much DOR expression was seen in the VPM and VPL nuclei (Supplementary Fig. 2I-2L). Quantification of the labeling intensity also confirmed similar DOR expression in the sensory thalamus of the WT and PRKO mice (Supplementary Fig. 2S).

The spinal trigeminal caudal nucleus is the central gateway for craniocephalic sensory/nociceptive signals and it also expresses PRs [6]. Hence, we evaluated if PR deletion also altered DOR expression in this region. The DOR immunoreactivity was present in the spinal trigeminal caudal nucleus of PRKO and WT mice (Supplementary Fig. 2M-2P), but the labeling intensity was similar between genotypes (Supplementary Fig. 2T). These studies indicated that the somatosensory cortex was the primary site of PR-regulated changes in DOR expression.

To complement the studies in the somatosensory cortex of PRKO mice, we evaluated the DOR immunoreactivity in the somatosensory cortex after PR activation. The DOR labeling intensity was substantially weaker in the somatosensory cortex of segesterone-treated animals than in the vehicle-treated control animals (Fig. 3I-3N). Quantification of the DOR labeling intensity in four animals for each treatment group revealed weaker DOR labeling intensity in segesterone-treated mice compared to that in the controls (Fig. 3O). The DOR labeling intensity was consistently lower in the segesterone-treated mice than in the vehicle-treated mice along the rostro-caudal axis of the somatosensory cortex (Fig. 3P, n=4 each, p=0.013, one-tailed Student’s t-test t=2.955, df=5.868). Taken together with the results in PRKO mice, these studies revealed that PR activation reduced somatosensory cortical DOR expression, whereas PR blockade increased it. These findings mirror the increased migraine susceptibility in animals treated with the PR agonist and the reduced migraine susceptibility in the PRKO mice uncovered in our earlier studies [6, 12].

### DOR expression in the superficial cortical layer neurons

Neurons of the somatosensory cortex are arranged in six layers, and these layers differ in their afferent and efferent connections [34]. Layer 4 neurons are the principal recipients of sensory inputs from the thalamus [34, 35]; these neurons also express PRs [24]. We assessed if the DORs were differentially expressed across the cortical layers. We used NECAB1 expression to mark layer 4 (Fig. 4A). The DOR immunoreactivity was stronger in the layers superficial to layer 4 and weaker in the deeper layers (Fig. 4A-B). PRKO mice had stronger DOR immunoreactivity across all the cortical layers; the differences were more prominent in the superficial layers (2/3) than in the deeper layers (Fig. 4C).

**Figure 4:**
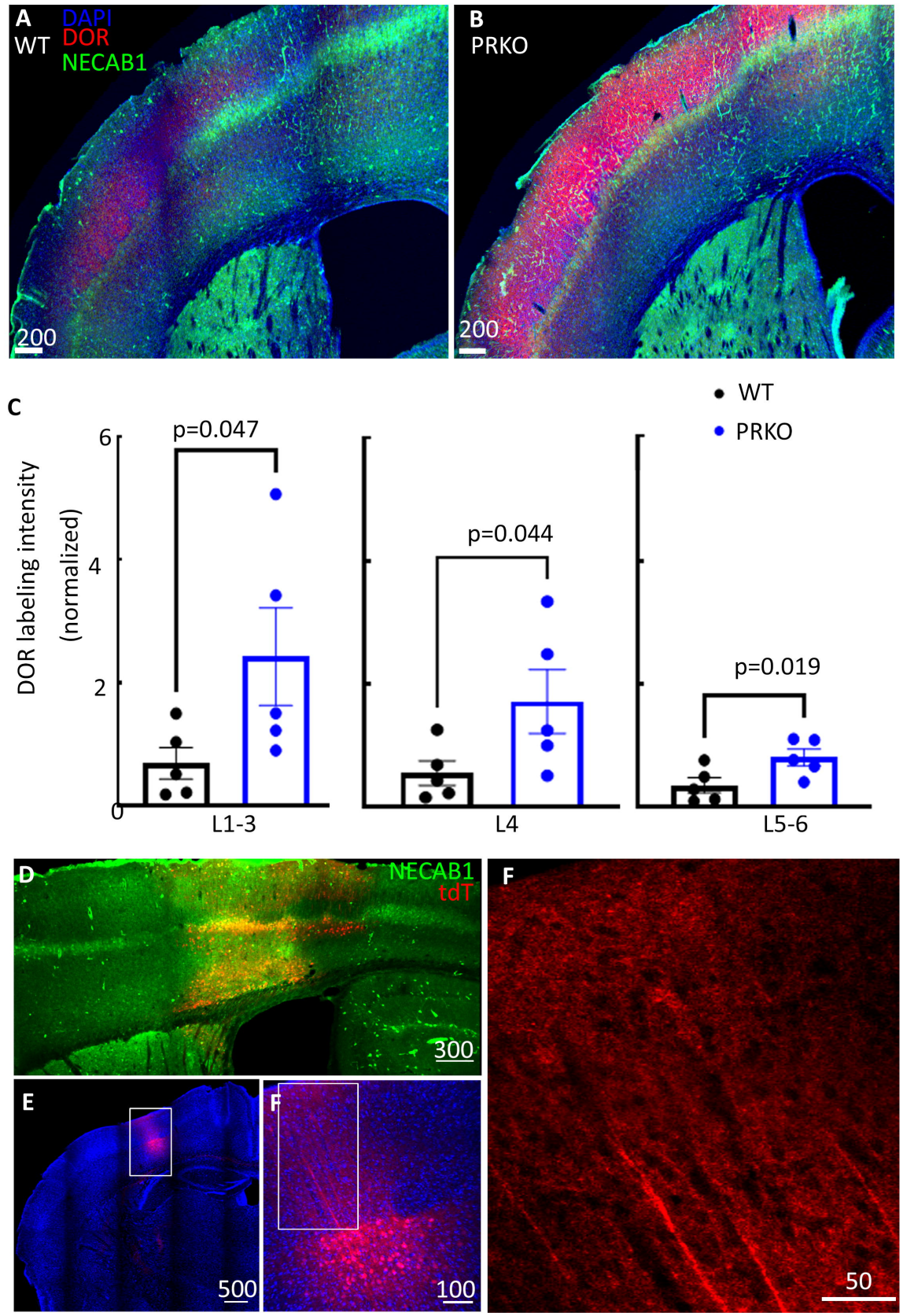
Layer-specific DOR expression. **(A, B)** Representative images showing DOR and layer 4 marker protein NECAB1 immunoreactivity, and DAPI-stained nuclei in the somatosensory cortex of WT and PRKO mice. **(C)** The quantification of the DOR immunoreactivity in layers 1-3, 4, and 5-6, n=5 each. The p-values of the unpaired one-sided t-test with Welch’s correction are marked: t=2.082, df=4.810 for L1-3, t=2.097, df=5.142 for L4, and t=2.483, df=7.956 for L5-6. **(D)** tdTomato (tdT)-labeled, PR-expressing somatosensory cortical neurons and NECAB1-immunopositive layer 4 (green). **(E, F)** tdTomato-labeled PR-expressing somatosensory cortical neurons and their projections. The marked area in E is magnified in F.

PRs are expressed primarily in the deeper layers of the somatosensory cortex; their expression is particularly concentrated in layer 4 marked by NECAB1 immunoreactivity (Fig. 4D). Layer 4 neurons project to L2/3 neurons; the tdTomato-labeled projections of these neurons extending to the superficial layers were evident (Fig. 4E-F). Furthermore, perisomatic punctate tdTomato fluorescence was also evident surrounding layer 2/3 neurons (Fig. 4G). Thus, layer 4 neurons express PRs, project to layer 2/3 neurons, and may modulate their activity via DORs.

### DOR activation and glutamatergic drive on L2/3 neurons

Immunohistochemistry studies suggested that DOR was expressed on L4 neuronal projections; DORs regulate network activity by modulating synaptic transmission [15]. Therefore, we evaluated whether DOR activation altered glutamatergic drive on layer 2/3 neurons. We recorded AMPA receptor-mediated spontaneous excitatory currents (sEPSCs) from layer 2/3 neurons before and after applying DOR agonist, SNC80 (Fig. 5A). SNC80 (1 μM) reduced sEPSC frequency (Fig. 5C, n=9 neurons from 4 mice), as evidenced by prolonged interevent intervals (Fig. 5B, p<0.0001, KS test). However, it did not alter the current amplitude (Fig. 5D). Thus, DORs expressed in the somatosensory cortex were functional and regulated glutamatergic drive to L2/3 neurons.

**Figure 5:**
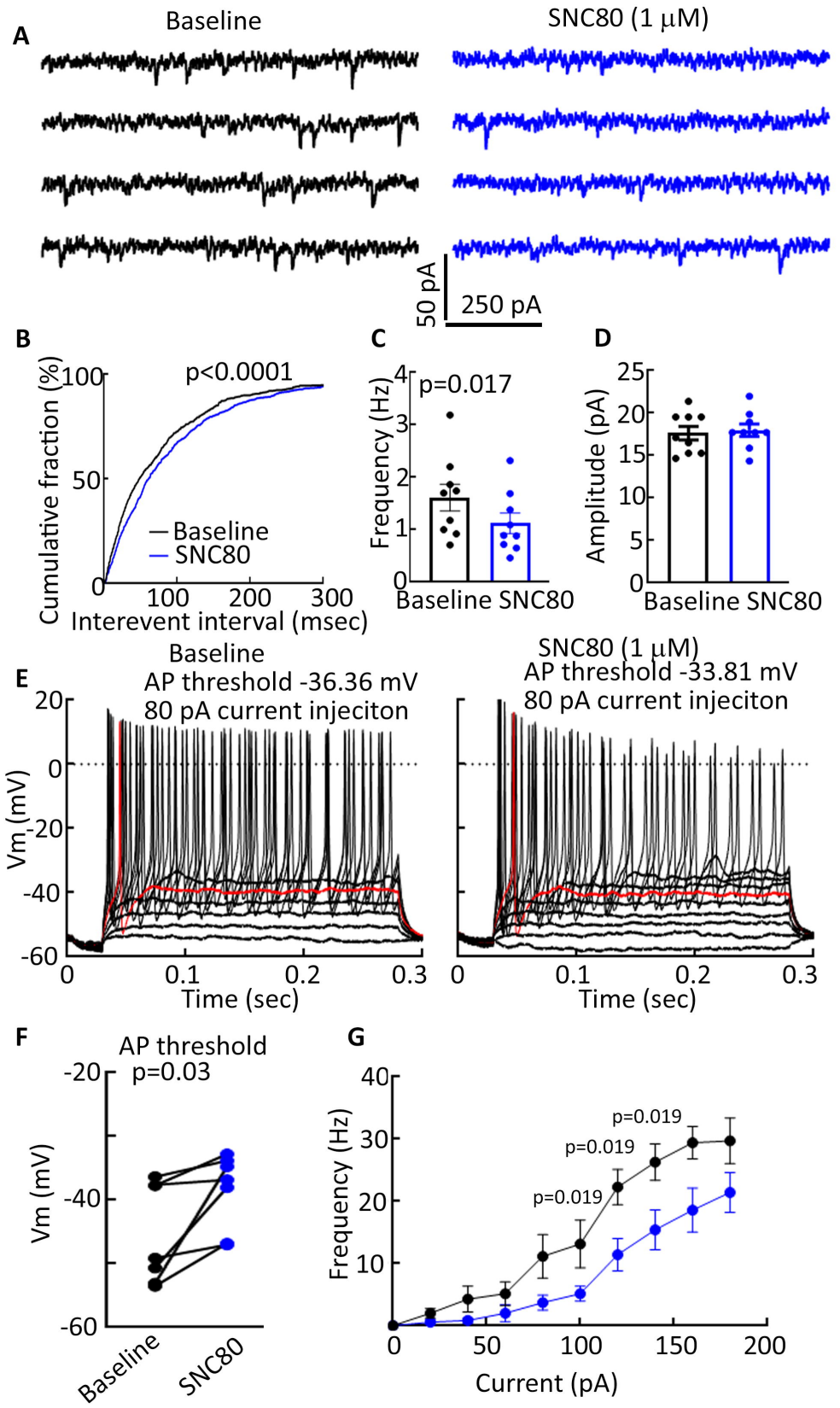
Effect of DOR activation on AMPA receptor-mediated glutamatergic transmission of layer 2/3 neurons and excitability of layer 4 neurons. **(A)** Representative voltage-clamp recordings from layer 2/3 neurons of a naïve C57Bl6 female mouse before and after DOR agonist SNC80 (1 μM) bath application showing AMPA receptor currents. **(B)** Cumulative distribution of sEPSC interevent intervals, n=9 neurons from 4 animals, p-value of the KS test is noted. **(C)** The sEPSC frequency before and after SNC80 application in each of the nine recorded neurons along with mean and SEM, the p-value of the paired Student’s t-test is marked (t=2.984, df=8). **(D)** Group means and SEM of the median amplitude before and after SNC80 bath application. **(E)** Representative traces of current injections and evoked action potentials. For the neuron shown in this example, at baseline the action potential threshold was -36.36 mV, which was reached with a current injection of 80 pA. For the same neuron, the action potential threshold rose to -33.81 mV, reached with a current injection of 100 pA following SNC80 perfusion (red lines). **(F)** Action potential threshold before and after SNC80 application, n=7 neurons from 6 mice. The p-value of the paired Student’s t-test is noted, t=2.833, df=6. **(G)** I-F curves showing mean and SEM of the action potential frequency and the respective current injection before (black) and afterSNC80 application (blue). The number of replicates is the same as in F, Two-way ANOVA revealed row factor p<0.0001, F (9, 120) = 32.93 and column factor p<0.0005, F (1, 120) = 35.18. The p-values of post-hoc pairwise comparisons between pre and post-SNC80 treatment groups where significant are marked.

We further confirmed DOR expression in L4 neurons and found that DOR activation altered L4 excitability. SNC80 application increased the action-potential threshold and reduced firing frequency (Fig. 5E). The average action potential threshold at baseline was -45 ± 3 mV, and it increased to -39 ± 2 mV (Fig. 5F; n= 7 cells from 6 animals, p=0.03 paired t-test, t=2.833, df=6). Fewer action potentials were generated by current injections of 100 to 150 pA following SNC80 perfusion compared to those at baseline (Fig. 5G). Thus, DOR blockade reduced excitability of layer 4 neurons and weakened the glutamatergic drive on the L2/3 neurons.

### DOR blockade abolished the differences in migraine-accompanying pain between the PRKO and WT mice

As described above (Fig. 1), PRKO mice have higher cephalic and extracephalic pain thresholds than the WT mice. If DORs played a critical role in protecting PRKO mice from pain, their blockade should abolish their behavioral distinction from WT mice.

The WT and PRKO mice were treated with NTG followed 30 min later with naltrindole, a specific and potent non-peptide DOR antagonist [36] (Fig. 6A). The pre-NTG periorbital mechanical thresholds were similar between the WT and PRKO mice (Fig. 6B, n=6 each, Supplementary Table 1), and post-NTG thresholds also decreased in animals of both genotypes when DORs were blocked. NTG injection decreased the periorbital pain threshold in the WT mice by 87 ± 8% (n=6) with DOR function intact and by 88 ± 2% (n=6) with DORs blocked by naltrindole (Fig. 6C). Because the extent of reduction in the pain threshold without and with naltrindole treatment was similar, the analgesic effect of DOR signaling seems to be minimum in the WT mice. On the other hand, NTG did not substantially lower the pain threshold in the PRKO mice; the change in the withdrawal threshold was 4 ± 10% (n=5). But when DORs were blocked, the pain threshold declined by 82 ± 5% (n=6). Thus, DORs appear to be a major endogenous analgesic mechanism in the PRKO mice.

**Figure 6:**
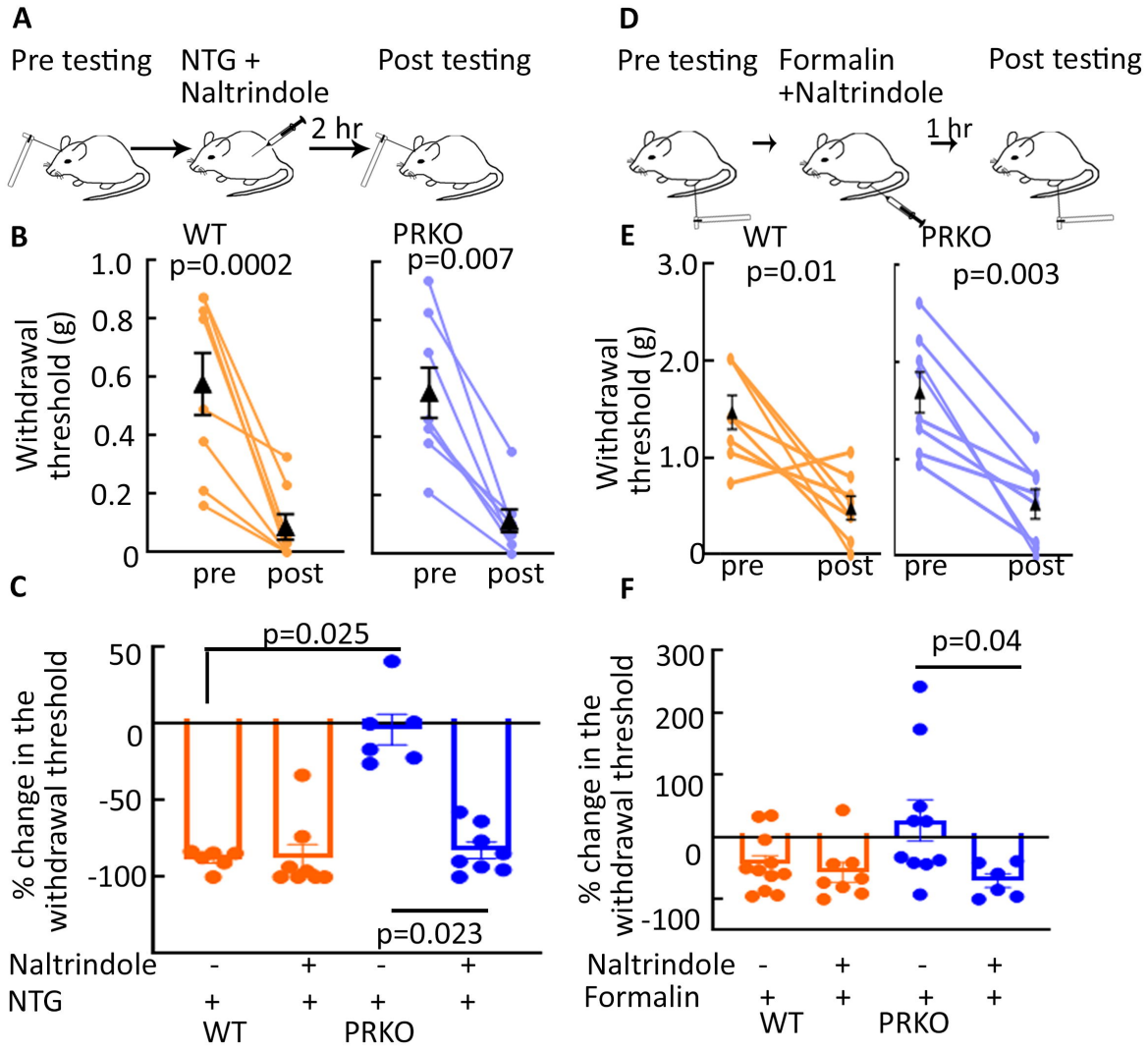
DOR blockade made PRKO mice susceptible to cephalic and extracephalic somatic pain. **(A)** Experimental schematic: animals received 3 mg/kg NTG and 30 min later naltrindole (3 mg/kg) was injected. **(B)** The periorbital pain threshold before and after NTG administration in individual animals, n=6 each. The group averages (black triangles) and SEM are also provided. Two-way ANOVA comparison: row factor p<0.0001, F (1, 46) = 78.86, column factor p=0.0002, F (3, 46) = 8.268, and interaction p=0.0027, F (3, 46) = 5.468. The p-values of Tukey’s multiple comparisons for pre- vs post-treatment are marked on the graph. The p-values of two-way ANOVA comparisons between PRKO and WT mice treated with NTG without or with naltrindole, where significant, are provided in Supplementary Table 1. **(C)** The change in the pain threshold in the WT and PRKO mice relative to the baseline threshold in each animal. Cohorts of animals of both genotypes either received NTG alone or NTG followed 30 min later with naltrindole. Kruskal-Wallis test, p=0.0017, the p-values of post-hoc pairwise comparisons are noted. **(D)** Schematic of the formalin assay. **(E)** Paw withdrawal threshold in the WT and PRKO mice, n=8 each, before and 1 hr after injection of formalin in the hind paw. Two-way ANOVA comparison: row factor P<0.0001, F (1, 28) = 40.77. Please see the supplementary Table 2 for p-values of post-hoc multiple comparisons. **(F)** Percent change in the paw withdrawal threshold in the formalin-injected WT and PRKO mice without or with naltrindole treatment. ANOVA: p=0.022, F (3, 31) = 3.686. The p-value of post-hoc pair-wise comparison is marked.

We also confirmed the robust endogenous analgesia exerted by the strong DOR expression in the PRKO mice in an extracephalic pain assay (Fig. 6D). PRKO mice with DORs blocked experienced formalin-evoked hind paw pain (n=8 each). Naltrindole-treated PRKO mice experienced formalin-evoked pain as did the WT mice (Fig. 6E). The extent of lowering of the withdrawal threshold was also larger in the PRKO mice with DORs blocked by naltrindole (Fig. 6F). Together, these studies suggest that the upregulated DOR expression in the PRKO mice was a major contributor to the endogenous analgesic mechanisms.

### PR deletion from the somatosensory cortical glutamatergic neurons partially suppressed migraine pain

The studies outlined above point to a critical role of somatosensory cortical PRs in regulating DOR expression and potentially pain. To confirm this role, we determined the effect of somatosensory cortex-specific PR deletion on DOR expression and cephalic pain susceptibility. We deleted PRs from the glutamatergic somatosensory cortical neurons using PR^fl/fl^ mice and AAV-mediated transduction to express CaMKII-Cre-GFP. We first confirmed that our strategy was efficient in reducing somatosensory cortical PR expression. We left one hemisphere untransduced to serve as a control and stereotactically injected AAVs in the other hemisphere to express CaMKII-Cre-GFP. PR mRNA expression in the CaMKII-Cre-expressing tissue was 59 ± 13% of that in the non-Cre-expressing control tissue (n=6). Furthermore, PR immunoreactivity was absent in the transduced neurons, while neurons in the surrounding non-transduced cortex and non-transduced contralateral cortex expressed PRs (Fig. 7A-C). Thus, we were able to decrease somatosensory cortical PR expression using AAV-mediated transduction.

**Figure 7:**
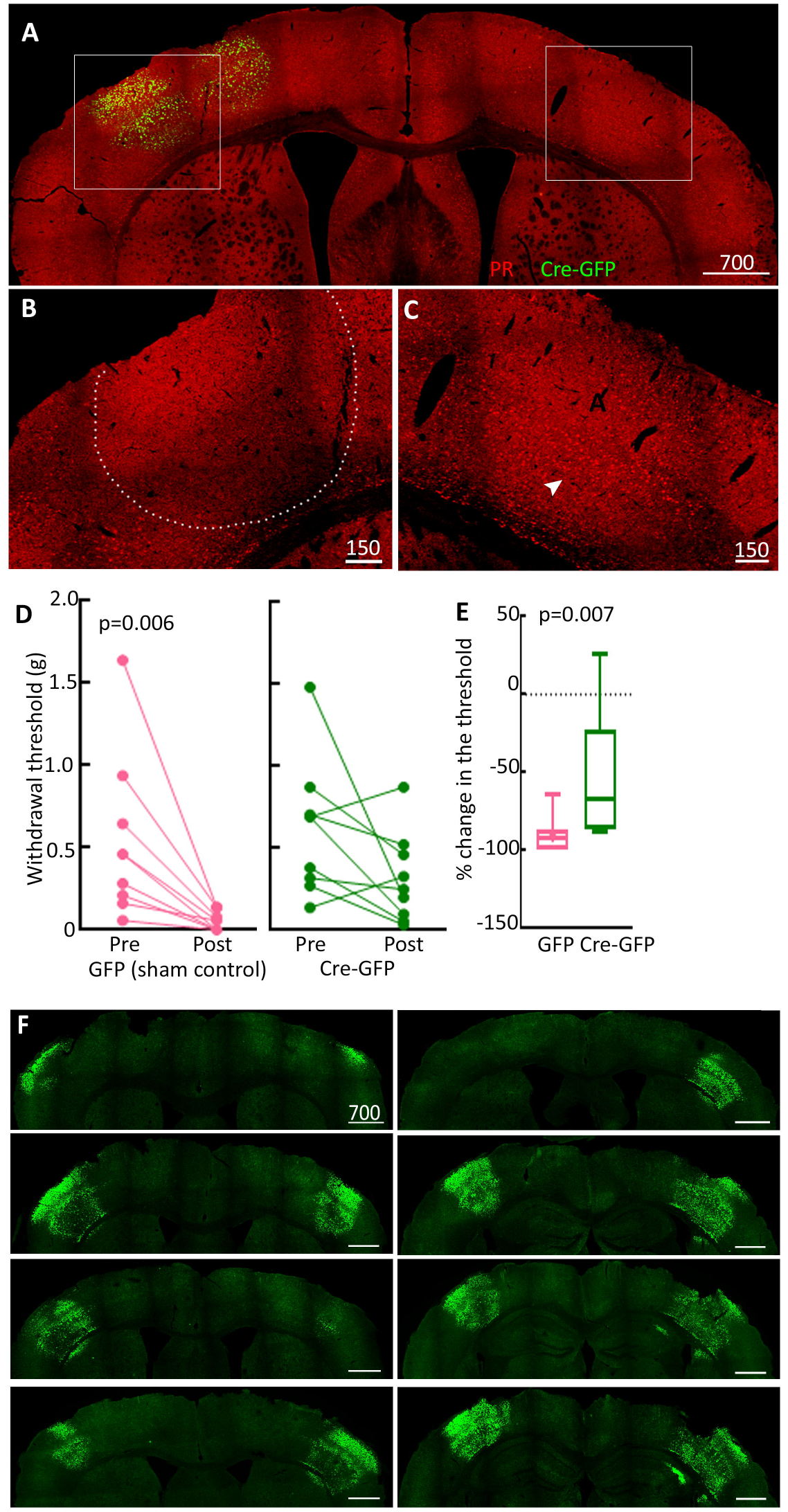
PR deletion from the somatosensory cortex also protected animals from migraine pain. **(A)** Images show the spread of Cre-GFP expression in the somatosensory cortex of a representative animal along the rostro-caudal axis. The scale bars are in μm. **(B, C)** Boxed regions from A showing loss of PR immunoreactivity in the transduced region and preserved PR immunoreactivity in the non-transduced contralateral cortex. The transduced neurons express GFP tagged to -Cre. The arrowhead points to the PR-immunoreactive neurons concentrated in the deeper layers. **(D)** The periorbital mechanical pain threshold in animals expressing GFP-tagged Cre in the somatosensory cortical principal neurons and in the sham controls (animals expressing only GFP), n=9 each. Two-way ANOVA row factor p= 0.0018, F (1, 32) = 11.61. The p-values of post-hoc pair-wise comparisons, where significant, are noted. **(E)** The percent change in the pain threshold between Cre-GFP and GFP-only expressing mice. The bars show the minimum-to-maximum spread, and the median. The p-value of the Mann-Whitney test is noted.

Subsequently, we evaluated the impact of somatosensory cortical PR deletion on NTG-induced cephalic pain. For these animals, AAV expressing CaMKII-Cre-GFP was injected in the bilateral somatosensory cortex to delete PRs. Control animals received bilateral injections of AAV expressing CaMKII-GFP in the somatosensory cortex. The periorbital withdrawal thresholds were similar in both groups of animals before NTG injection (Fig. 7D). The control mice experienced a substantial lowering of the periorbital withdrawal threshold following NTG injection (p=0.006, Two-way ANOVA post hoc pre vs post comparison). The periorbital withdrawal threshold did not decrease significantly in the Cre-expressing mice (Fig. 7D, p=0.07, Two-way ANOVA post hoc pre vs post comparison). NTG lowered the pain threshold by 91 ± 4% in control mice, and by 52 ± 15% in the mice lacking PRs in the somatosensory cortex (Fig. 7E, p=0.007, Mann-Whitney test).

We assessed the GFP fluorescence to confirm the expression of Cre-GFP and the extent of transduction. The GFP fluorescence was evident in 83 ± 6% of the sections encompassing the somatosensory cortex (Fig. 7F), and 41 ± 4% of the somatosensory cortical area contained GFP fluorescence. Thus, somatosensory cortex-specific PR deletion also conferred protection from cephalic pain in mice.

Finally, we assessed if the lower PR expression in the somatosensory cortex and accompanying protection from cephalic pain were associated with higher DOR expression. Indeed, the DOR mRNA expression in the transduced cortex was 1.6 ± 0.26 times that in the control cortex (1.02 ± 0.13, n=10 each, p=0.03, Student’s t-test with Welch’s correction, t=2.02, df=13.2). Thus, conditional deletion of PRs from the somatosensory cortex of adult mice also increased DOR mRNA expression and protected animals from pain.

## Discussion

This study identifies DORs as a molecule contributing to the pain-regulating actions of PR signaling. We have previously found that PR activation increases pain susceptibility, whereas mice lacking PRs are protected from pain [6, 12]. Here, we demonstrate that (1) PR activation down-regulates and blockade upregulates cortical DOR expression, (2)The expression of proenkephalin mRNA that encodes the precursor of enkephalin, a high affinity DOR ligand, was higher in the PRKO mice than in the WT mice, (3) Immunohistochemistry studies suggested that DOR was expressed on L4 neuronal projections; DOR activation reduced excitatory synaptic transmission on layer 2/3 neurons, (4) blocking DORs abolishes pain behavior differences between the WT and PRKO mice, and (5) somatosensory cortex-specific PR deletion alleviates migraine pain.

The findings presented here provide a precise mechanism underlying progesterone modulation of pain that makes women more prone to experience chronic pain during reproductive years. Consistent with these findings, other studies have shown that female reproductive hormones progesterone and estrogen regulate opioid receptors in different brain regions [19, 37, 38]. Estrogen treatment in ovariectomized rats increases hippocampal and thalamic MOR expression, whereas combined estrogen and progesterone treatment reduces MOR expression in the hypothalamus and corpus striatum [37].

Pain behavior assays also suggest altered nociception and opioid receptor expression following progesterone or estrogen treatment. Ovariectomized rats treated with estrogen, progesterone, or both have higher sensitivity in a hot plate assay and fewer KOR binding sites in the whole-brain extracts [39]. OPR expression also fluctuates during estrous cycles in rats; MOR expression in whole-brain lysates is higher on the morning of proestrus and lower on the afternoon of estrus [37].

DORs are abundantly expressed in the cortex, amygdala, and striatum, moderately in the hippocampus, pontine nucleus, spinal cord, and dorsal root ganglia, and weakly in the hypothalamus [40]. Sensory and nociceptive stimuli converge on the somatosensory cortex, which integrates these signals. PRs are also abundantly expressed in the cortex, amygdala, hippocampus, and hypothalamus [6, 41, 42]. However, PR-regulated changes in DOR expression were evident only in the somatosensory and insular cortices. PR deletion did not impact DOR expression in the anterior cingulate cortex or sensory thalamic nuclei. In addition to increased DOR expression, PRKO mice also showed increased expression of the DOR ligand peptide pro-enkephalin, suggesting that endogenous DOR signaling could be upregulated in these mice. The bidirectional changes in DOR expression and corresponding differences in pain susceptibility are in agreement with prior studies with DOR knockout mice. Mice lacking DOR experience higher inflammatory pain [41], develop severe mechanical pain, and show greater sensitivity to cold allodynia following sciatic nerve injury [43].

The DOR immunoreactivity was primarily localized to the superficial layers of the somatosensory cortex, whereas PRs are concentrated in the deeper layers, prominently in L4. A prior study has found that in the rat somatosensory cortex, L4 stimulation-evoked AMPA and NMDA receptor currents of L2/3 neurons are attenuated by DOR agonists [44]. We also found a reduced frequency of AMPA receptor currents recorded from L2/3 neurons following DOR agonist SNC80 application. Electron microscopy studies have localized DORs in the neuronal soma in the deeper layers of the insular cortex, whereas the DORs in the superficial layers localize to the axonal varicosities [45]. The stronger DOR immunoreactivity in L2/3 neurons of the somatosensory cortex may also originate primarily from L4 neurons.

Ultrastructural studies are needed to assess whether the stronger DOR immunoreactivity in the superficial layers of the somatosensory cortex of PRKO mice also originates from the projections of the L4 neurons. L4 acts as a checkpoint for sensory information arriving from the sensory thalamus. PRs may regulate the activity of these neurons to control its spread to superficial layers, which integrate sensory inputs and participate in higher-order processing of nociceptive information.

The current study measured receptor expression but did not directly assess ligand release or downstream signaling. OPRs regulate neuronal activity by reducing voltage-gated Ca^2+^ channel activity and enhancing potassium channel activity. OPR agonists, including those acting on DORs, reduce Ca^2+^ influx and evoked glutamate release in cortical slices [46, 47]. In agreement with these findings, application of DOR agonist SNC80 reduced excitability of L4 neurons. The threshold to action potential generation rose and the frequency of action potentials fired in response to current injections reduced following DOR activation with SNC80. Thus, the DORs expressed in the somatosensory cortical neurons were functional and contributed to reducing excitability and synaptic drive of the principal neurons. These findings raise the possibility that PRKO mice may have reduced excitatory drive on the L2/3 somatosensory cortical neurons. Follow-up electrophysiological studies should compare the excitatory drive on L2/3 neurons in the PRKO and WT mice.

The behavioral studies establish that DOR signaling is functionally required for pain protection in PRKO mice. Pharmacological inhibition of DORs with naltrindole completely abolished the protection against both nitroglycerin-induced cephalic hypersensitivity and formalin-induced inflammatory pain.

The ability of DOR blockade to reverse analgesia across two distinct pain models suggests that PR-dependent regulation of DOR signaling is a broader mechanism controlling nociceptive processing. Importantly, somatosensory cortex-specific PR deletion also provided partial protection from pain in experimental migraine. These findings indicate that modulation of DOR signaling may have therapeutic potential for multiple pain conditions influenced by hormonal fluctuations. DOR blockade also produces conditioned place aversion in a model of peripheral nerve injury [48], suggestive of their role in regulating cognitive and affective aspects of pain.

The MORs are commonly targeted for pain management; however, these receptors are also implicated in opioid addiction through their role in the reward system [49-51]. Also, the MOR availability may be lower in chronic migraine patients [52]. On the other hand, DORs are emerging targets for migraine treatment; their activation attenuates migraine-accompanying pain in experimental animals [53]. These receptors may also be a therapeutic target for post-traumatic and medication overuse headaches [54, 55]. The observed PR-regulation of DOR may be important from a therapeutic perspective.

In conclusion, this study identifies a previously unrecognized interaction between PR signaling and the endogenous opioid system. Our findings demonstrate that PR signaling negatively regulates cortical DOR expression and that DOR activity is coupled to pain susceptibility. These findings provide novel insights into the molecular mechanisms underlying hormone-dependent pain and suggest that targeting PRs may represent a promising strategy for the treatment of migraine and other chronic pain disorders influenced by progesterone signaling.

## Acknowledgements

This work is partially supported by NINDS grants R21 NS 140790-01A1 to SJ and R37 NS119012 to JK

## Disclosure

The authors have no relevant disclosures. Grammarly software was used to edit the language.

## Author contributions

Conceptualization: Suchitra Joshi, Jaideep Kapur, John Williamson

Manuscript: Suchitra Joshi, Jaideep Kapur, John Williamson

Investigation, data analysis: Suchitra Joshi, Daniel Etcheberrygaray, Huayu Sun, Fayaz Naqshbandi, Phoebe van den Oord

Supervision: Suchitra Joshi

Funding acquisition: Suchitra Joshi, Jaideep Kapur

## Figure legends

**Supplementary Figure 1:** Images from representative WT and PRKO mice showing the rostro-caudal spread of the DOR immunoreactivity in the somatosensory cortex. The scale bars are in μm.

**Supplementary Figure 2:** DOR immunoreactivity in the anterior cingulate, insular, sensory thalamus, and spinal trigeminal caudal nucleus in the WT and PRKO mice. **(A-D)** The DOR and NeuN immunoreactivity in the anterior cingulate cortex of representative WT and PRKO mice. **(E-H)** DOR and NeuN immunoreactvity in the insular cortex. **(I-L)** DOR and NeuN immunoreactivity in the sensory thalamic nuclei: posterior (PO), ventroposteromedial (VPM), and ventroposterolateral (VPL). The boxed regions from F and H are magnified in G and I, respectively. **(M-P)** DOR immunoreactivity in the spinal trigeminal caudal nucleus. **(Q)** Comparison of DOR immunoreactivity in the anterior cingulate cortex of PRKO and WT mice. **(R)** DOR immunoreactivity in n=5 WT and PRKO mice each. The p-value of the unpaired one-tailed Student’s t-test with Welch’s correction is marked on the graph, t=2.285, df=6.498. **(S)** DOR immunoreactivity in the combined VPM, VPL, and PO, n=5 WT and PRKO mice each. **(T)** The normalized DOR labeling intensity in the spinal trigeminal caudal nucleus (Sp5C), n= 5 each.

**Supplementary Table 1:** Details of Tukey’s post-hoc multiple comparisons for the data presented in Figures 1B and 6B; n=6 WT NTG, n=6 PRKO NTG, n=8 WT NTG+naltrindole, n=8 PRKO NTG+naltrindole.

| Comparisons | Adjusted P-value |
|---|---|
| **WT** |  |
| Pre vs post-NTG | <0.0001 |
| Pre vs post-NTG+naltrindole | <0.0001 |
| **PRKO** |  |
| Pre vs post NTG+naltrindole | <0.0001 |
| Post-NTG vs post NTG+naltrindole | <0.0001 |
| **WT vs PRKO** |  |
| Post-NTG | 0.0002 |

**Supplementary Table 2:** Details of Tukey’s post-hoc multiple comparisons for the formalin test data presented in Figures 1D and 7F; n=11 WT without naltrindole treatment, n=8 WT treated with naltrindole, n=9 PRKO without naltrindole, n=8 PRKO treated with naltrindole.

| Comparisons | Adjusted P-value |
|---|---|
| **WT** |  |
| Pre vs post formalin | 0.0041 |
| Pre vs post formalin+naltrindole | 0.0107 |
| **PRKO** |  |
| Pre vs post formalin+naltrindole | 0.0032 |
| Post formalin vs post formalin+naltrindole | 0.0035 |
| **WT vs PRKO** |  |
| Post-formalin | 0.0115 |

## Notes

### Competing Interest Statement

The authors have declared no competing interest.

