## Supplementary figures and images for "Nuclear progesterone receptors regulate pain through delta opioid receptors"

### supplementary figure 1.tif

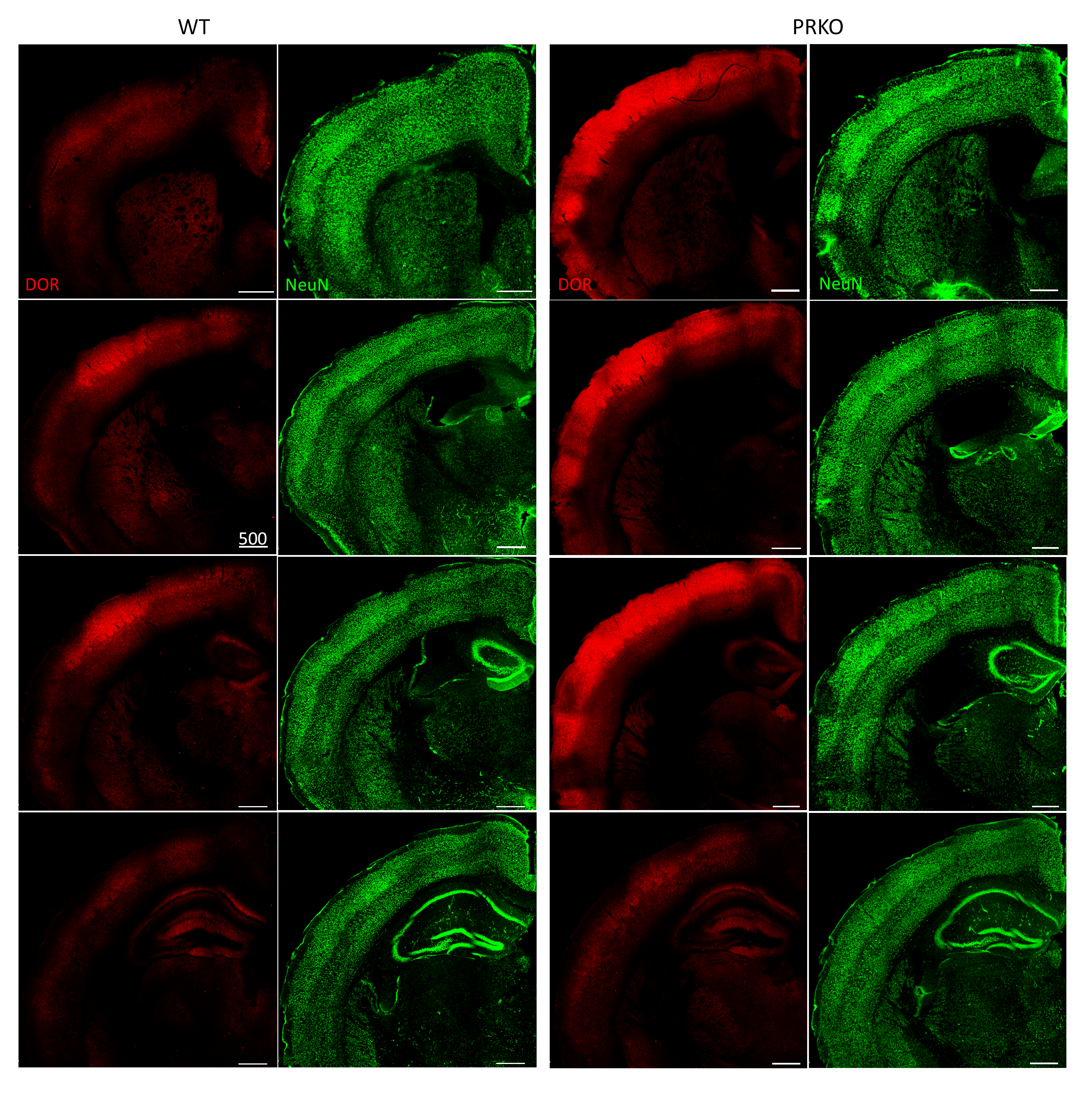

### supplementary figure 2-v2.tif

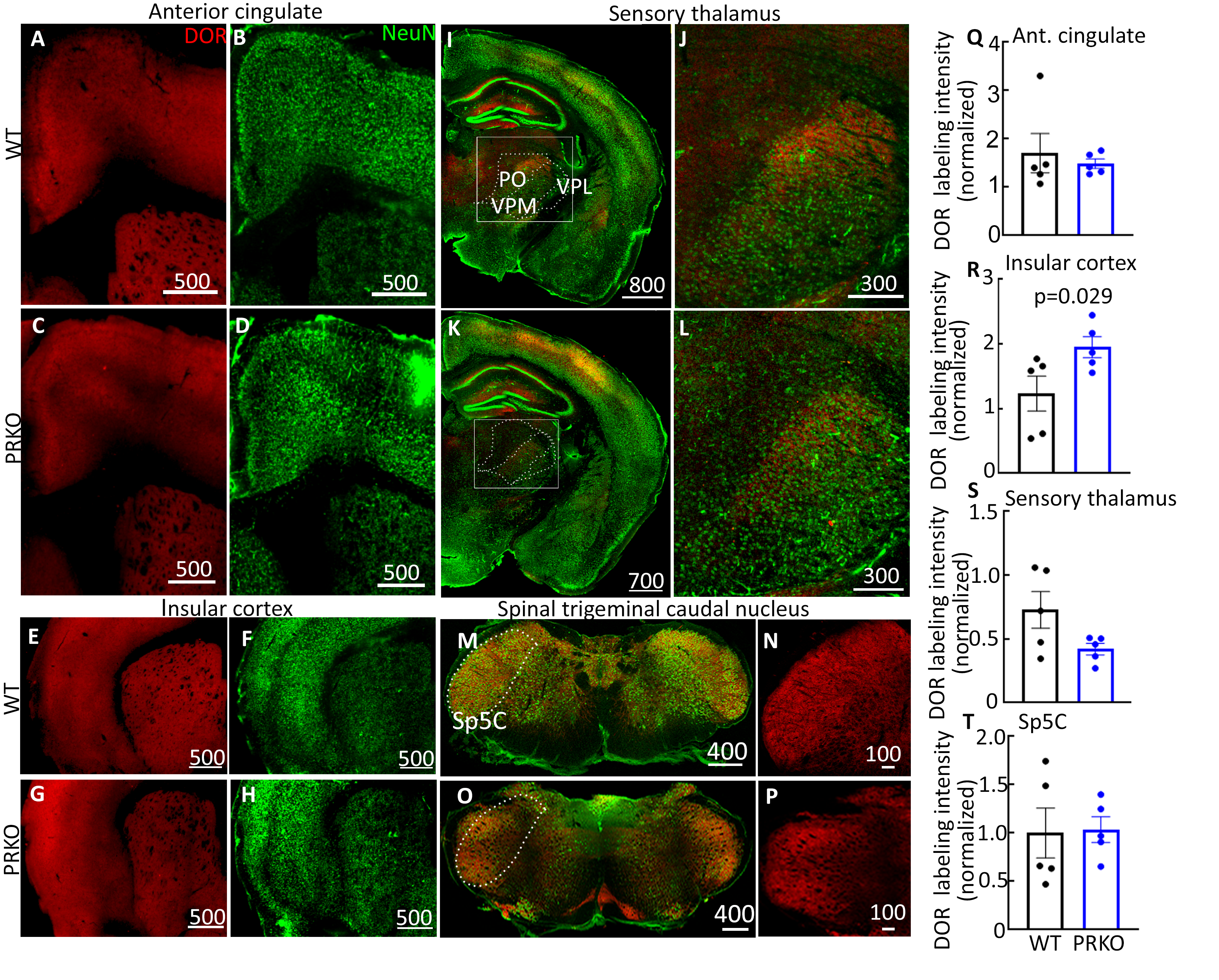
